# Guiding a generative model of protein motion with enhanced-sampling methods

**DOI:** 10.64898/2026.11.29.770068

**Authors:** Qing Shao

## Abstract

Partially unfolded states and folding intermediates are rarely reached by molecular dynamics started from the native state, and the enhanced-sampling methods that push simulations over such barriers still need the simulation. Here the same ideas steer a generative model of protein motion, trained on molecular dynamics of many proteins, that proposes how a backbone moves over a time lag; no molecular dynamics is run. A flat-bottomed condition restraint on a collective variable requests a structural feature, and a history-dependent bias of the exploratory on-the-fly probability enhanced sampling (OPES) type pushes the search away from the structures already found. Every proposed structure is rebuilt to all atoms and minimised in implicit solvent under a restraint against stereocentre inversion: none of 803,971 kept structures in the 280 runs of the guidance-scheme and mode comparisons contains an inverted stereocentre, nor do the runs that request a feature, and the rebuilt peptide units of the domains are planar to within 0.15°. From the native state of the FF domain, Fyn SH3 and the engrailed homeodomain, unguided generation reaches force-field minima with the topology of published folding intermediates, and in GB3 minima with a displaced helix or a cracked hairpin. Only the model reaches the undocked helix-1 arrangement of the engrailed homeodomain (4 of 5 runs); moves along soft vibrational or elastic-network modes of the same size, or two and three times larger, reach it in none. Once a run has reached the FF helix-4-loss class, the history-dependent bias raises the number of class members about 55-fold at 150 cycles and about 13-fold at 300; by the pre-specified criterion no scheme reached a protein class sooner or in more runs than unguided generation. When a feature is requested, 9 of 12 pre-specified conditions returned minima that still show it after unrestrained minimisation, at 3.6–9.8 times the rate at which unguided generation yields qualifying structures; the gain held against new unguided runs in 9 of the 11 successful conditions, and component-removal runs place it on the condition restraint. The structures are strained local minima, and we do not estimate their populations.

## Introduction

Partially unfolded states and folding intermediates that are populated at the percent level and exchange with the native state on the millisecond time scale shape how a chain finds its fold and how it misfolds [1–4]. Averaged observables are dominated by the most populated state. Relaxation-dispersion experiments report the population, exchange rate and chemical shifts of a minor state, but determining its structure requires dedicated restraint sets and has been done for only a few proteins [1, 2, 5]. Molecular dynamics would show the structures directly, yet a transition that occurs once per millisecond is rarely seen in a routine simulation started from the native state. Enhanced-sampling methods such as metadynamics and OPES were developed to push simulations over such barriers, by biasing collective variables either away from regions already visited or toward a chosen region. They still need the simulation, and they work only as well as the variables describe the change of interest [6–11].

Generative models of protein structure, some of them trained on molecular dynamics, draw many conformations quickly [12–17]. Left to themselves, they follow the distribution they were trained on. They have no way to move away from what they have already produced or toward a requested structural change, and their local geometry (bond lengths, peptide planarity, stereochemistry) is not guaranteed.

Here enhanced-sampling ideas steer such a model without any molecular dynamics. The model, trained on all-atom molecular dynamics of other proteins, proposes how the backbone of a given structure moves over a time lag. A restraint on a collective variable, which we call the condition restraint, requests a chosen structural feature. A history-dependent bias of the OPES-explore type (the exploratory variant of OPES, in which the bias is built from the density of the conformations sampled so far) is constructed from the structures the search has already found and pushes new moves away from them. Each signal acts in two places: as a force on the structure being generated, and as a weight in the choice of parent structures, from which the next moves start. Each proposed structure is then rebuilt to all atoms, minimised in implicit solvent under a restraint that forbids inversion of stereocentres, and kept only if the minimum passes physical quality filters. The search itself runs no molecular dynamics; short simulations supply the reference statistics of one stereochemistry filter, and one longer set serves only for comparison (Methods). With this search we ask which conformational states outside the native basin are reached from the native structure, whether they are force-field minima and how strained they are, how a history-dependent bias or a flat-bottomed condition restraint changes what the search returns, and which structural features can be requested.

Enhanced-sampling ideas have begun to be used to steer structure predictors and generative emulators. Metadiffusion adds metadynamics-like hills, pairwise repulsion between generated structures and harmonic steering of collective variables to structure generation by Boltz-2 [18, 19]; AF3-ReD adds a metadynamics-inspired repulsion in C*α* RMSD from earlier predictions to AlphaFold3 [20, 21]; and METALICA applies well-tempered metadynamics with replica exchange to BioEmu [17, 22]. Guidance with a metadynamics-like bias, and harmonic steering of a collective variable to a target value, therefore already exist, and our condition restraint is related to the latter. Here the guided model moves an existing structure over a time lag, in an iterative search from one native structure. Every structure it proposes is checked by force-field minimisation and stereochemical filters, and a requested feature counts only if it survives unrestrained minimisation. Several families of guidance were compared under pre-specified criteria with unguided generation, with searches along vibrational and elastic-network modes, with runs from which one component was removed and with replicate runs, and the targets are the topologies of folding intermediates of small domains, reached from the native state.

## Results

### Every kept structure is a force-field local minimum with correct stereochemistry

Minimisation in the force field, under a restraint against stereocentre inversion, turns every proposed backbone into an all-atom local minimum with the correct handedness. No kept structure of any run counted here contains an inverted stereocentre: none of 803,971 kept structures in 280 runs, with and without guidance (Fig. 1b). These are the 60 control runs without the model (40 at the model’s step and 20 at two and three times it), 25 unguided runs (FF, SH3, EnHD, GB3 and Ala12) and the 195 guided runs of the guidance-scheme studies of Supplementary Table 1 (per-study counts in Supplementary Note 7). The guided runs that request a feature, shown in Fig. 4, and those with one component removed were checked in the same way and contain no inverted centre either. In a sample of rebuilt structures the largest C–N bond deviation is 0.014 Å, and peptide units of GB3, FF, SH3 and EnHD are planar to within 0.15°.

**Figure 1.**
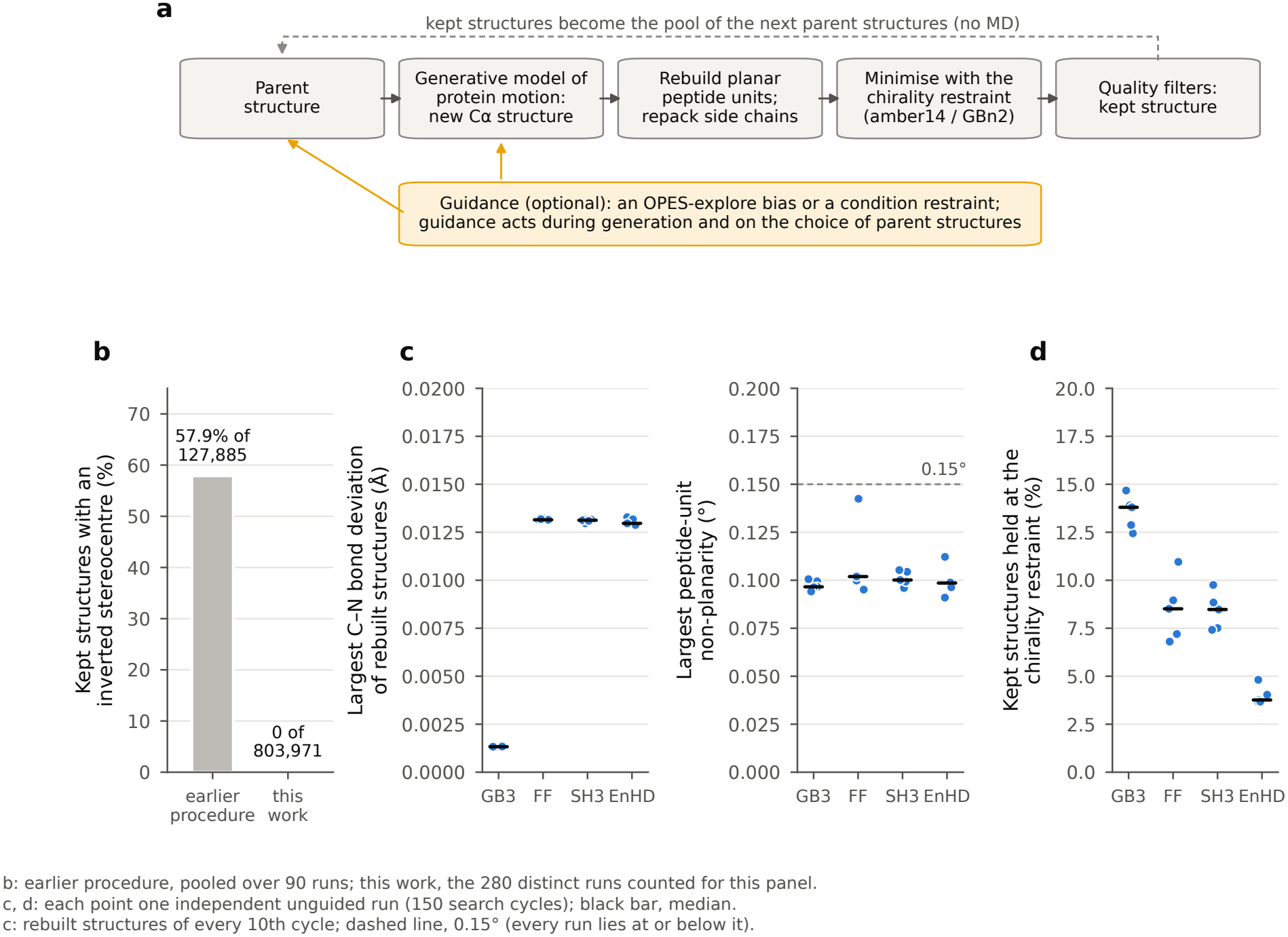
From a guided backbone **(C***α***) candidate to a verified all-atom minimum.** (a) The method: a generative model of protein motion proposes how the C*α* trace of a parent structure moves; enhanced-sampling guidance (an OPES-explore bias or a condition restraint) acts as a force on the structure being generated and chooses the next parent structures; each candidate is rebuilt with planar peptide units, its side chains are repacked, and it is minimised under the chirality restraint; quality filters decide whether it is kept. (b) Stereochemistry before and after the correction: 57.9% of 127,885 kept structures of the earlier procedure contained an inverted centre; none of 803,971 kept structures in 280 distinct runs does (the guided and unguided runs of the guidance-scheme studies of Supplementary Table 1 and the runs of the mode comparison of Fig. 5; per-study run counts in Supplementary Note 7). (c) Backbone geometry of rebuilt structures: largest C–N bond deviation (≤ 0.014 Å) and peptide-unit planarity (at most 0.15° for GB3, FF, SH3, EnHD), both measured on the rebuilt structures before minimisation. These are backbone measures; strain at C*α*–C*β* and in the N–C*α*–C angle is described in Methods. (d) Fraction of kept structures that are restraint-held, per system, in the unguided runs of this set (FF 6.8–11.0%, SH3 7.4–9.8%, EnHD 3.7–4.8%, GB3 12.4–14.7%).

The handedness has to be enforced, because a C*α* trace underdetermines the all-atom structure. Two consecutive C*α* atoms fix the length of a peptide unit but not the rotation of its plane, and the trace carries no information on the handedness of C*α* or of the Thr and Ile C*β*. In our earlier procedure, residue templates were placed rigidly on the new C*α* positions, which left C–N distances of 3–7 Å across peptide bonds. Because amber14 has no term that resists inversion at a tetrahedral carbon, the first steps of minimisation left 57.9% of 127,885 kept structures with at least one D centre, with minimised energies biased low by about 100–200 kJ/mol per inverted centre (Fig. 1b).

The corrected procedure builds every peptide unit planar with ideal bond lengths and predicts the one free quantity, the rotation of the plane about the C*α*–C*α* axis, from the local C*α* geometry (median error 5.5° on X-ray structures not used to fit it). Minimisation carries a one-sided restraint on the signed volume of every stereocentre (the chirality restraint), which is exactly zero for a healthy L centre and so leaves the minimum of a healthy structure where it is (Methods).

A kept structure whose minimum rests partly on the chirality restraint (restraint energy above 0.01 kJ/mol) is called restraint-held; restraint-held structures are excluded from every count of structures in a class (their fraction per system is shown in Fig. 1d and discussed in Limits).

### From the native state, unguided generation reaches strained minima with the topology of folding intermediates

To ask which states outside the native basin the search reaches, we defined structural classes before the runs, from the secondary-structure elements and contacts of the start structure alone (Fig. 2). For FF, helix 4 is lost (helical fraction below 0.6) while helices 1 and 2 are kept. For Fyn SH3, strand *β*5 is detached (no *β*1–*β*5 backbone hydrogen bond, *β*5 strand fraction below 1/3) while *β*2–*β*4 are kept. For EnHD, the three distances between helix centres lie within the range of the 25 NMR models of the 1ZTR intermediate [3], widened by 1 Å, with each helix at least 50% helical; we call this the 1ZTR helix arrangement. A second EnHD class, the helical loop 25–27, has at least two of the three loop residues 25–27 in helical conformation (by backbone dihedrals). For GB3, a helix-displaced and a hairpin-cracked class are defined by loss of the start structure’s C*α* contacts (native-contact fraction Q < 0.7). A run reaches a class when it produces at least 20 structures of that class. None of FF, Fyn SH3 or EnHD is in the model’s training data (Table 1).

**Figure 2.**
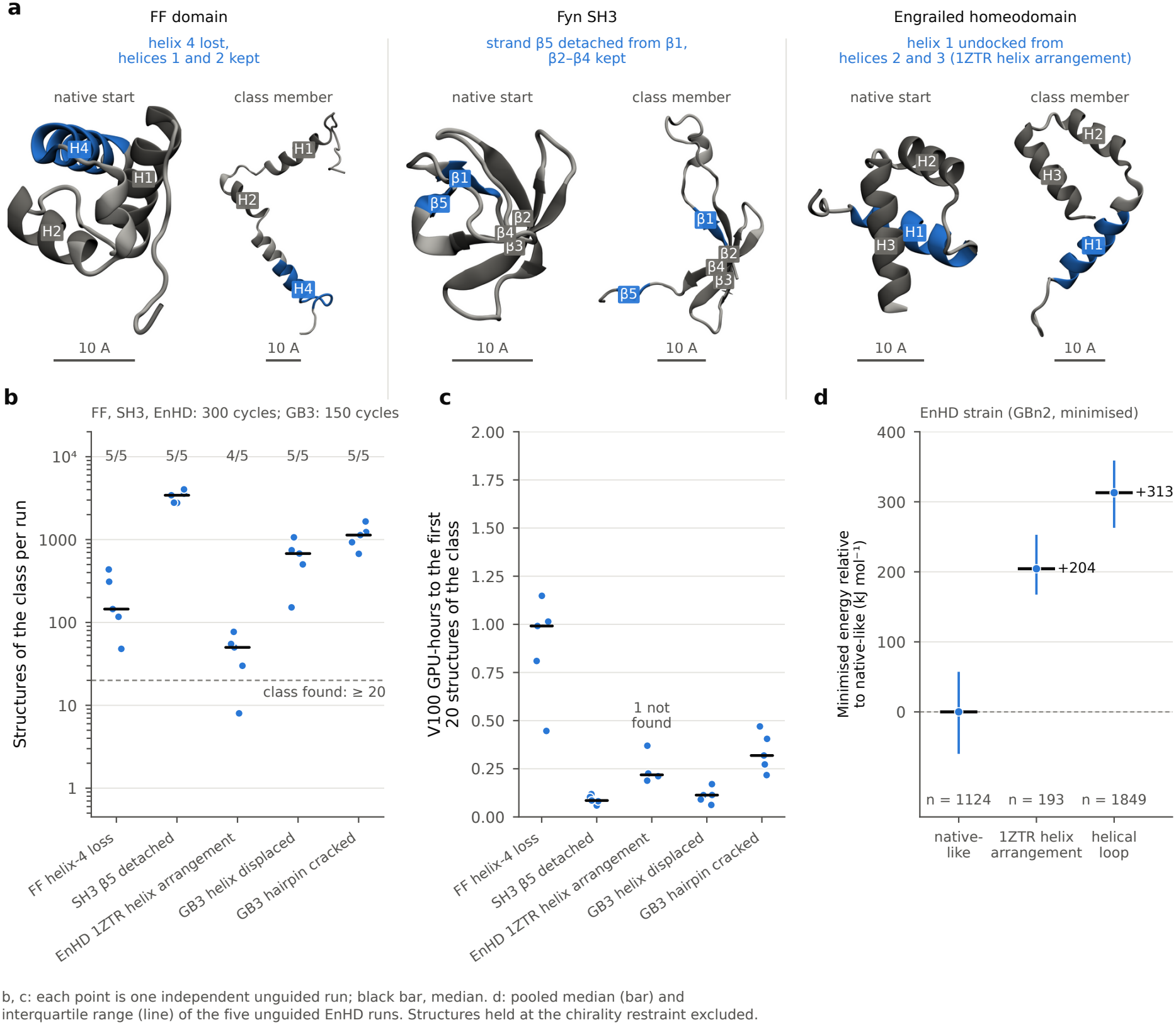
From the native state, unguided generation reaches strained minima with the topology of folding intermediates. (a) Class definitions drawn on structures: for FF (helix 4 lost, helices 1 and 2 kept), Fyn SH3 (strand *β*5 detached from *β*1, *β*2–*β*4 kept) and EnHD (helix 1 undocked from helices 2 and 3, the 1ZTR helix arrangement), the native start structure beside one member of an unguided 300-cycle run that is not restraint-held, the most typical member of the class; class-defining elements in blue; each image has its own 10 Å scale bar. The classes are defined by three descriptors each and admit largely extended chains, as the FF member shows. (b) Structures of each class per independent run (five runs; restraint-held structures excluded; FF, SH3 and EnHD at 300 cycles, GB3 at 150 cycles). (c) V100 GPU-hours to the first 20 structures of each class (same runs); the time to the first single structure is given in the text; all times are search wall-clock time on V100 GPUs, set-up excluded. (d) Strain of the EnHD class members, as the minimised GBn2 potential energy of structures in the 1ZTR helix arrangement (+204 kJ/mol) and in the helical loop 25–27 class (+313 kJ/mol) relative to native-like structures of the same five unguided runs (pooled median and interquartile range).

**Table 1.** Overlap of the test systems with the training data. Identity is the number of identical residues in the best local alignment divided by the query length. For T4 lysozyme, 7p41_D is a human mARC1–T4L fusion whose T4L module is wild type over residues 1–161, and 4epi_A is a pesticin–T4L fusion carrying the engineered disulfide mutations I3C/I9C/C54T/L164C. Neither chain carries L99A, C97A, G113A or R119P, so the L99A cavity is absent from the training data and Leu99 is wild type in both chains. A search of the 1,938 training chains, and of two ATLAS chains added after training, found no other T4L chain.

| **System** | **Closest training entry** | **Identity / coverage** | **Training stage that saw it** | **Statement** |
|---|---|---|---|---|
| FF domain (1UZC) | none above chance | ≤ 0.35 (BLOSUM62), short local blocks | — | not in training data |
| Fyn SH3 (2LP5 start) | none above chance | ≤ 0.34 | — | not in training data |
| EnHD (1ENH) | none above chance | ≤ 0.35 | — | not in training data |
| GB3 (2OED [41]) | mdCATH 1em7A00 (56-residue protein-G domain) | 0.80 over 54 residues | stage 1 only (320–450 K) | homologue in the first training stage |
| T4 lysozyme L99A and L99A/G113A/R119P (3DMV start) | ATLAS 7p41_D, 4epi_A (T4L fusions) | 0.981 (158/161) and 0.957 (157/164) | all three stages | wild-type T4L in the training data (300 K ATLAS MD); L99A cavity absent |
| Ala5, AAPAA, Ala12 | no poly-Ala segment longer than nine residues; no training chain shorter than 38 residues | — | — | outside the training distribution |

Each run is a sequence of search cycles. In each cycle up to 20 kept structures serve as parent structures, and each gives rise to three candidates (Methods). The kept structures of a run that are not restraint-held, one minimum per candidate, form its record. Unguided generation reached every class. Within 300 cycles the FF helix-4-loss class appeared in all five runs, with 48–436 structures per run; the first appeared after a median of 0.28 V100 GPU-hours. All five SH3 runs detached *β*5, taking a median of 15 cycles (range 11–21, about 0.09 GPU-hours) to accumulate 20 such structures. Four of the five EnHD runs reached the 1ZTR helix arrangement and held 30–77 members of it by cycle 300; the first came at 0.13 GPU-hours and the twentieth at 0.23. In GB3, a displaced helix took a median of 0.10 GPU-hours to appear and a cracked hairpin 0.18, and every run produced both.

Each of these structures is a force-field minimum with the topology of the intermediate, whereas an experiment sees the intermediate as a populated, fluctuating ensemble. Their strain can be measured directly. In the EnHD runs, the median minimised potential energy of structures in the 1ZTR helix arrangement lies 204 kJ/mol, and that of structures in the helical loop 25–27 class 313 kJ/mol, above native-like structures of the same runs (potential energies, without an entropy term). In GB3 both classes are frequent in the search record (hairpin-cracked 44–79% of a run’s structures); these are counts of minima and carry no information on populations.

One 40-*µ*s set of GBn2 simulations of EnHD at 310 K that we ran previously did not visit the 1ZTR helix arrangement in any of its 800,000 frames; the helix 1–helix 2 centre distance reached at most 19.2 Å, against the class edge of 20.7 Å. This observation applies to that set of trajectories only.

### A history-dependent bias enriches the FF helix-4-loss class once it is reached

A run that reaches a class may still produce few structures of it. The history-dependent bias grows where the search has already been, in a space of collective variables taken from the start structure’s own elements, and pushes new moves and the choice of parent structures away from densely visited regions (Methods). On FF the bias enriched the class (Fig. 3a). A typical guided run produced 995 helix-4-loss structures in 150 cycles against 18 for a typical unguided run, about 55-fold, with per-run values of 76–1,489 guided and 2–151 unguided. By 300 cycles the typical guided run had produced 1,853 against 145, about 13 times more (per run 1,202–2,937 and 48–436); summed over the five runs of each condition, the ratios are about 17 and 10.

**Figure 3.**
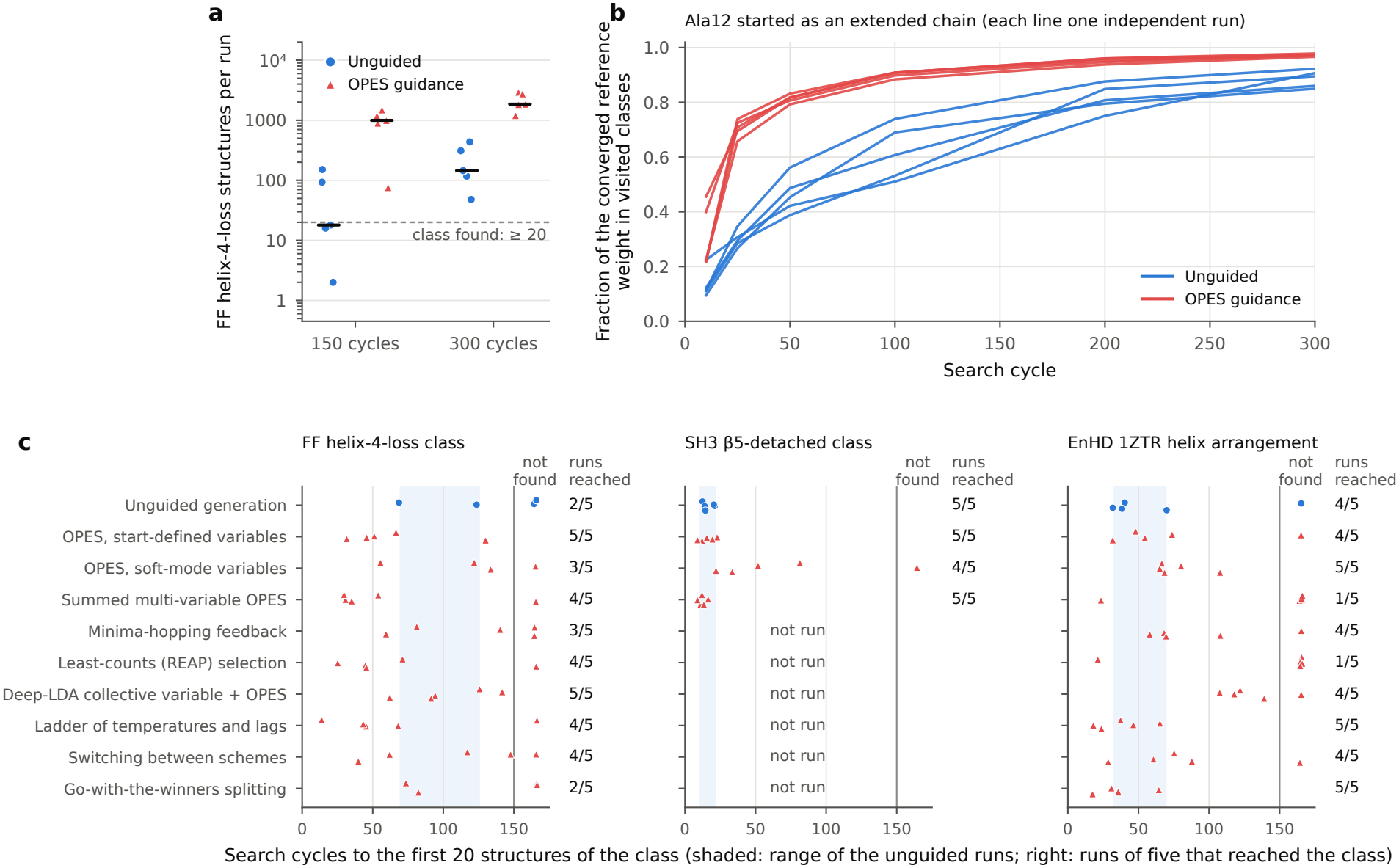
A history-dependent bias enriches the FF helix-4-loss class once it is reached. (a) FF helix-4-loss structures per run for unguided and OPES-guided generation at 150 and 300 cycles; the dashed line marks 20 structures (class found: at least 20 structures per run). (b) Ala12 from the extended chain: fraction of the converged same-force-field reference weight covered versus cycle, unguided and guided. (c) Search cycles to the first 20 structures of each target class for the guidance schemes tested, against unguided generation (FF and EnHD; SH3 was run with three schemes only). Runs that did not reach a class within 150 cycles are plotted at “not found”, and the number of runs (of five) that reached the class is given at the right of each row; by the pre-specified criterion, which counts runs that never reached the class, no scheme arrived earlier (Supplementary Table 1).

**Figure 4.**
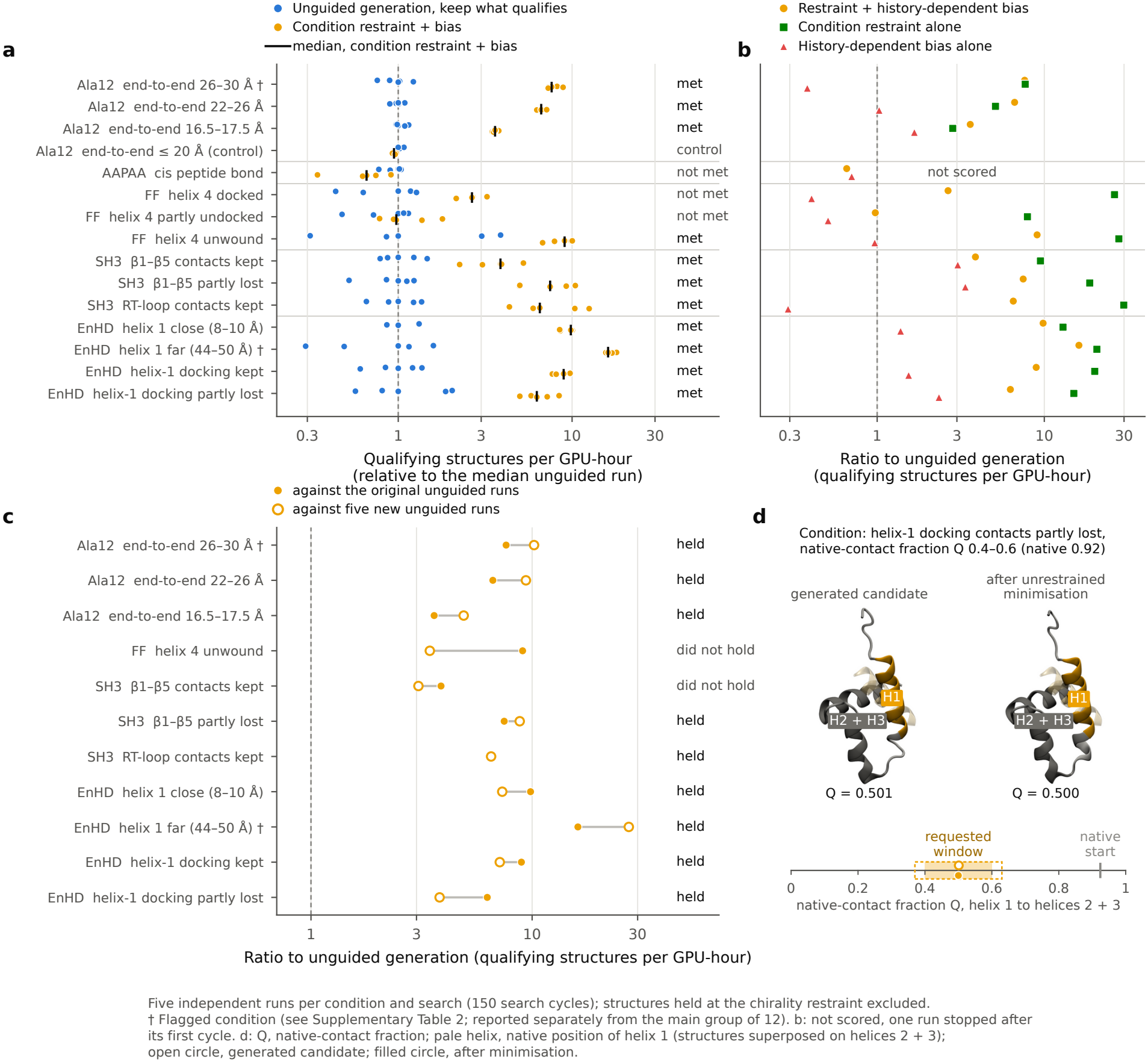
A flat-bottomed condition restraint returns minima that keep the requested feature. (a) Qualifying structures per GPU-hour relative to keeping the qualifying structures of unguided generation, for the 14 conditions and the negative control, grouped by system (marked: the negative control, and the two conditions flagged before the runs as possibly not approachable from the start structure). (b) The same ratio with the condition restraint alone and with the history-dependent bias alone (ratios only; the FF “helix 4 docked” restraint-alone condition has a high ratio but failed the validity criterion, Supplementary Table 2). (c) Ratio against five new, independent unguided runs. (d) A worked example: one EnHD structure generated under the condition ‘helix-1 docking contacts partly lost’ (the native-contact fraction Q between helix 1 and helices 2 and 3 asked to lie in 0.4–0.6; native 0.92), before and after unrestrained minimisation: Q = 0.501 before and 0.500 after. Helix 1 stays helical and is displaced across the face of helices 2 and 3 (pale helix: its native position); over all 1,903 qualifying structures its median displacement is 3.9 Å and 96% keep at least 80% of helix 1 helical, so this condition returns a helix that slides while staying folded.

Counts of a rare class vary widely between runs of a stochastic search, because runs leave the native basin at different times and travel different distances, so we report each run (Fig. 3a) and quote the typical run rather than a mean. The counts are of structures distinct at 0.5 Å C*α* RMSD; clustering at 1.0 Å lowers the FF counts by less than 1% (Methods, Structural classes). Distinct structures need not lie in distinct free-energy basins.

On a peptide for which a converged reference in the same force field exists, guidance also shortened the search. Ala12 was started as an extended chain, and progress was measured by W, the fraction of the reference population that falls in the conformational classes visited (Methods). Guided generation covered half of the reference weight after 16 cycles (13–19), against 66 (46–119) for unguided generation, about four times sooner, with non-overlapping ranges over five runs each (Fig. 3b). Choosing the least-visited structures as parent structures (REAP) gave the same result (18 cycles, 13–18). For Ala5 and AAPAA, guided and unguided generation both covered 99% of the reference weight within 300 cycles.

On the proteins, unguided generation already leaves the native basin on its own, and guidance acts on what is generated after a run has arrived at a class. No guidance scheme met its pre-specified criterion (reaching a class in more runs, or sooner, than unguided generation) on any protein class (Fig. 3c; Supplementary Table 1). On FF, several guided runs that reached the class arrived earlier than the unguided runs that did (with the summed multi-variable bias, after 29–55 cycles against 70 and 125), but counting the runs that never reached it, no scheme met the criterion. On the proteins, the effect of guidance is the FF enrichment.

### A flat-bottomed condition restraint returns minima that keep the requested feature

A specific arrangement can also be requested, for example helix 1 of EnHD undocked or a given end-to-end distance in Ala12. The request is a condition restraint: a flat-bottomed restraint on a collective variable, zero inside the requested window, whose force steers generation whenever the variable lies outside the window and which also decides which structures become parent structures. A structure counts only if the variable lies in the window after minimisation with the chirality restraint alone (Fig. 4; Methods; the 14 conditions besides the negative control, their windows and outcomes are given in Supplementary Note 6 and Supplementary Table 2).

Nine of the 12 conditions in the main group met every pre-specified criterion, yielding 3.6–9.8 times (median 6.6) more qualifying minima per GPU-hour than unguided generation yields when its qualifying structures are simply kept. Two further conditions had been flagged before the runs as perhaps unreachable from the start structure, because a short test run could not show their windows to be reachable; the protocol held them out of the main group, and both also met the criteria, at 7.6 and 16 times. In each successful condition all five guided runs lie above the best unguided run, and the pre-specified validity criterion holds. A negative-control condition that unguided generation already satisfies 92% of the time gives a ratio of 0.95, so guidance does not inflate trivially satisfied conditions. The restraint does not create the structures: in most conditions a larger fraction of structures lies inside the window before minimisation than after, and only the post-minimisation fraction is counted.

Pre-specified runs from which one component was removed located the gain. The condition restraint alone, with parent structures still chosen by closeness to the condition but without the history-dependent bias, met the criterion in 11 of the 13 conditions that could be scored, including one FF condition that the full scheme failed; the bias alone met it in 3 of 14. Without the bias, the number of qualifying structures per GPU-hour was matched or raised in 11 of 13 conditions (1.0–9.9 times the full scheme), so the gain comes from guidance toward the condition. Against five new, independent unguided runs, 9 of the 11 successful conditions held.

### Only moves drawn from the generative model reach the undocked EnHD arrangement

Because the model was trained on molecular dynamics, the structures it proposes might simply follow the softest harmonic modes of the start structure; if so, a search that moves along those modes without the model should find the same classes. In one such search each move is a thermally weighted combination of the ten softest vibrational modes of the start structure; in the other, each move uses 20 modes of an elastic network built on the parent structure. Both were matched to the model’s own distribution of C*α* displacements per move and used the identical rebuild, minimisation and quality filters (Fig. 5; Methods; Supplementary Note 4).

**Figure 5.**
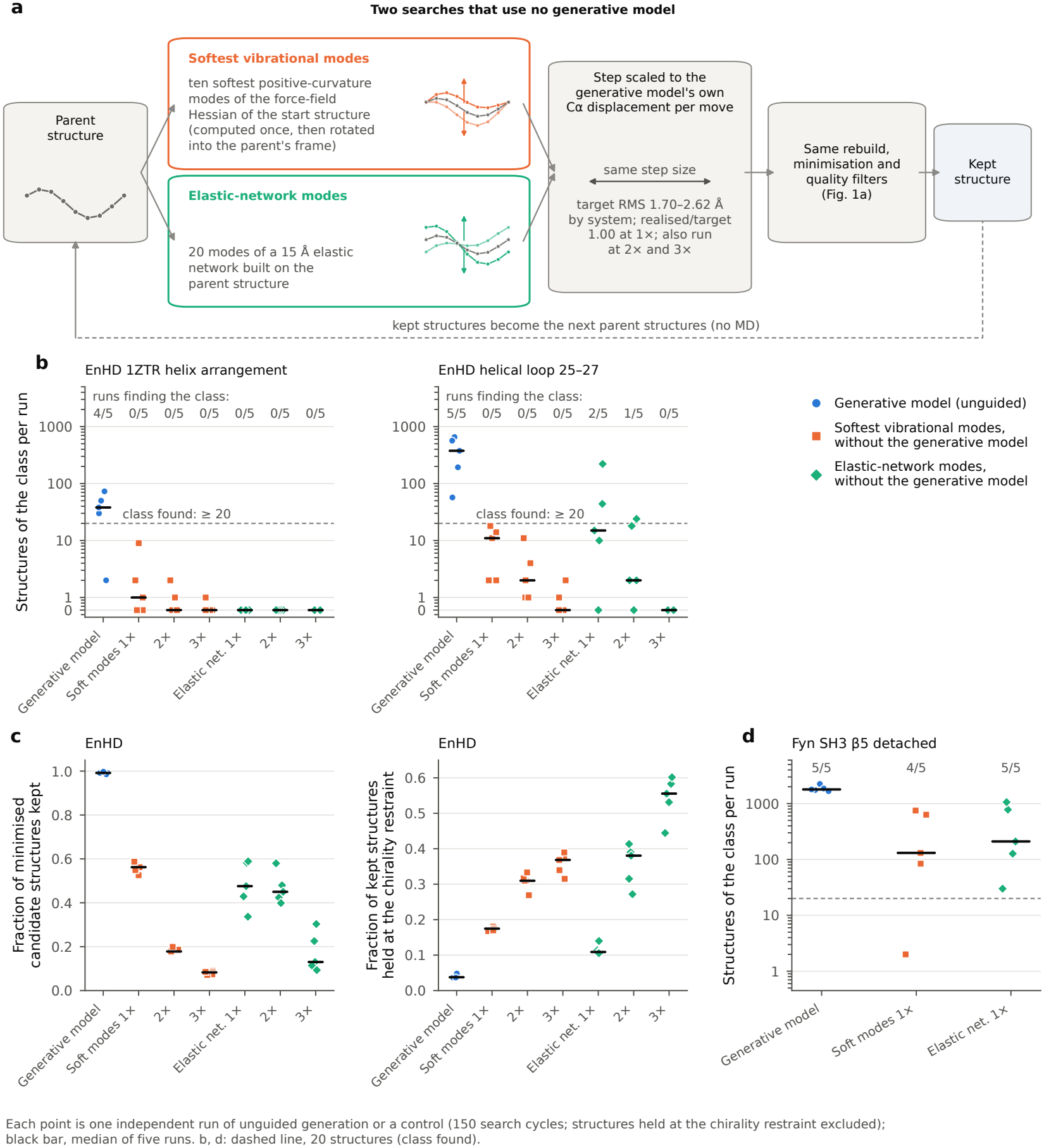
Only moves drawn from the generative model reach the undocked EnHD arrangement. (a) The two control searches: moves along the ten softest vibrational modes of the start structure, and along 20 elastic-network modes of the parent structure, scaled to the model’s step distribution (schematic). (b) Runs (of five) finding each EnHD class for the model (at its own step) and for both controls at 1×, 2× and 3× the model’s step: the 1ZTR helix arrangement in 4/5 model runs and in no control run; the helical loop 25–27 in 5/5 model runs, in no soft-mode run at any step, and in 2/5, 1/5 and 0/5 elastic-network runs at 1×, 2× and 3×. (c) Fraction of minimised candidates kept and fraction of kept structures that are restraint-held, per search and step size. (d) SH3 *β*5-detached structures per run for the model and the controls.

Only the model reaches the undocked helix-1 arrangement of EnHD: within 150 cycles the 1ZTR helix arrangement appeared in 4 of 5 runs with the model and in none of the 10 runs of the two mode-based searches, nor in any of their runs at two and three times the step. The model’s candidates survive minimisation and the quality filters in 96–100% of cases (median per system), against 40–72% for the mode-based searches, and on SH3 the model produces 8–14 times more class members per run.

On EnHD the mode-based searches produce at most 9 structures of the 1ZTR helix arrangement in any run. The helical loop 25–27 appeared in 5 of 5 runs with the model, in none with the soft-mode search and in 2 of 5 with the elastic-network search. The soft-mode search travels as far from the start as the model (median C*α* RMSD 12.2 Å for both) without producing the 1ZTR helix arrangement, so distance travelled alone does not undock helix 1. On SH3 the model and the elastic-network search find the *β*5-detached class in 5 of 5 runs and the soft-mode search in 4 of 5.

Single mode-based runs keep 34–83% of their minimised candidates, and more of the mode-based structures end against the chirality restraint (FF: 26–34% of kept structures, against a median of 8.5% for the model). Enlarging the step does not recover the missing class: at two and three times the model’s step neither mode-based search found either EnHD class in more than 1 of 5 runs. The median kept fraction falls to 8–45%, and in the elastic-network search at three times the step a median of 56% of the kept structures end against the restraint.

### Limits

The search gives no weights. Its record holds one minimum per candidate, generated by a guided model whose output is not Boltzmann-distributed and further shaped by the quality filters. The enhanced-sampling biases serve only to steer the search; we use them for no free-energy estimate and attempt no reweighting. We therefore report strained local minima and do not estimate their populations, and averages over the record are not used as ensemble averages or as tests; the GB3 residual dipolar couplings serve only as a consistency check of the native-like state (Supplementary Note 5).

Each structure is a single minimum on the potential energy surface, so its strain by itself says nothing about how a real intermediate forms or how populated it is. Part of the +204 and +313 kJ/mol of the EnHD classes is an artefact: a single minimum carries neither the chain entropy nor the solvent rearrangement that stabilise a real partially unfolded state, and the construction adds strain of its own through C*α*-only generation, a backbone rebuilt from locally predicted plane rotations, side chains rotated only about C*α*–C*β*, and implicit solvent. Before minimisation, 5–10% of rebuilt alanine-peptide structures contain a peptide unit more than 10° from planar, and all rebuilt structures carry strain at the C*β* stereocentre (Methods, All-atom rebuild).

Restraint-held structures, whose minimum rests partly on the chirality restraint, are excluded from every class count. They make up 3.7–11% of kept structures in the unguided runs of FF, SH3 and EnHD and 12–15% in the GB3 runs.

On three of the four classes tested, the history-dependent bias did not increase the yield. Pooling five runs at 150 cycles, unguided and guided generation produced 193 and 194 structures of the 1ZTR helix arrangement and 1,849 and 1,588 of the helical loop 25–27; on the Fyn SH3 *β*5-detached class the guided runs produced about half as many (4,786 against 9,323).

By the pre-specified criterion, the mode comparison shows a contribution of the model only on EnHD. On FF the mode-based searches reached the class in 5 of 5 runs against 2 of 5 for the model within 150 cycles, and on GB3 they reached the hairpin-cracked class sooner (median cycle of the twentieth structure 56 for the model, 26 for the soft-mode search and 11 for the elastic-network search).

Two excited-state classes that we defined from the literature [23] were not found in T4 lysozyme within 300 cycles from the ground state of L99A or of the triple mutant (0 of 5 runs each), and 24–30% of the kept structures were restraint-held.

Three of the 14 conditions besides the negative control failed: a cis peptide bond in AAPAA, and two FF conditions (helix 4 partly undocked, and helix 4 kept docked, which failed the validity criterion with 14% restraint-held structures, also with the restraint alone) (Supplementary Table 2). The condition windows were defined from the unguided runs that also serve as the comparison, so the comparison is not independent of the choice of windows. Three pre-specified attempts to retrain the model on its own verified structures did not give gains on proteins not used for retraining that could be attributed to the verified structures (Supplementary Note 3).

The work covers small folded domains and short peptides; longer disordered chains, whose records would be shaped by the chain-collapse filter set for folded proteins, are outside its scope. It rests on one force field (amber14/GBn2), one generative model and five runs per condition. GB3 has an 80%-identical homologue that the model saw in its first training stage, and wild-type T4 lysozyme is in the training data, although the L99A cavity is not (Table 1).

## Discussion

Steered by a flat-bottomed condition restraint, a generative model of backbone motion returns force-field minima that keep a requested structural feature, and the component-removal runs attribute this to the restraint and the choice of parent structures it drives. Without any guidance, the same model already leaves the native state of FF, Fyn SH3, the engrailed homeodomain and GB3 and reaches partially unfolded minima with the topology of published intermediates; the restraint lets one specify which of these classes is returned. The history-dependent bias concentrates generation on a class once a run has reached it, and which class it helps depends on the variables it is built from. All of these structures are verified minima with correct stereochemistry, and none is assigned a population.

The comparison with mode-based searches says something about the motions involved. Harmonic soft modes of the start structure describe the first steps away from the native basin, and for GB3 and SH3 they find the same classes as the model. They do not reach the undocked EnHD arrangement, where helix 1 has to leave its packing against helices 2 and 3 and the motion is anharmonic, and their candidates are more often rejected after minimisation or held by the chirality restraint, even with larger steps. A model trained on molecular dynamics of many proteins may carry information about which large moves remain physically realisable, and guidance then steers among those moves.

The structures of the minor states themselves would be tested most directly by experiments sensitive to them: hydrogen exchange, relaxation dispersion with chemical-shift or RDC restraints on the excited state, and single-molecule distance distributions [23–26].

## Methods

### Force field, minimisation and quality filters

Structures are minimised in amber14 [27] with GBn2 implicit solvent [28] (OpenMM [29]; 300 vacuum iterations followed by up to 2,000 GBn2 iterations, tolerance 10 kJ/mol/nm, single precision). Throughout, a one-sided chirality restraint *E* = *k_χ_* · max(0*, v*_0_ − *σv*)^2^ acts on the signed volume *v* of every stereocentre (C*α* of every non-Gly residue, Thr C*β*, Ile C*β*). Here *σ* = ±1 is the sign of the L form, *v*_0_ is 0.4 times the signed volume of a healthy centre, and *k_χ_* = 10^9^ kJ/mol/nm^6^. The restraint is zero for a healthy L centre, and the reported energy is the unrestrained energy of the final coordinates. A minimum is kept if it passes five quality filters: no inverted centre; negative potential energy per atom; local stereochemistry consistent with a reference (adjacent C*α*–C*α* distances, at most 15% Ramachandran outliers, C*α*–C*α* ≤ 4.2 Å); for folded proteins, at least 50% of the start structure’s helix and strand residues retained; and, also for folded proteins, no chain collapse, that is, no two of three chain segments closer than 0.85 of their smallest centre-to-centre distance in the reference structures. The stereochemistry references for GB3 and EnHD were built from 2-ns reference simulations; FF, SH3 and T4L used a reference pooled from those, without new simulation. A kept structure is restraint-held if its chirality-restraint energy exceeds 0.01 kJ/mol, and restraint-held structures are excluded from all counts of structures in a class.

### All-atom rebuild

Before rebuilding, a C*α* trace is projected onto distance ranges taken from 1,485 X-ray chains (≤ 1.6 Å resolution, one chain per 30%-identity cluster): i,i+1 = 3.8 ± 0.1 Å, i,i+2 = 5.11–7.29 Å, i,i+3 = 4.77–10.7 Å, and non-bonded C*α*–C*α* ≥ 3.6 Å. Nearly all generated structures of folded proteins already satisfy them and are left unchanged. Each peptide unit C*α*(i)–C(i)–O(i)–N(i+1)–C*α*(i+1) is then built planar with Engh–Huber bond lengths for any C*α*–C*α* distance (cis below 3.3 Å). This fixes the unit up to one angle, the rotation of its plane about the C*α*–C*α* axis, which a small network predicts from the local C*α* geometry (residues *i* − 2 to *i* + 3: virtual bond angles and dihedrals, chain ends, Gly and Pro, cis units); it was fitted to the same X-ray chains and has a median error of 5.5° on chains not used to fit it (Supplementary Note 9). C*β* is placed from N, C*α* and C, so every C*α* is L by construction, and template side chains are superposed on the new backbone. The bond and planarity checks of Results are backbone measures. N, C and O follow deterministically from the predicted plane rotation (residual errors in Supplementary Note 9), but the linear formula for the C*β* position is exact only at the ideal N–C*α*–C angle, which a rebuild from a C*α* model does not control. In rebuilt GB3 structures the N–C*α*–C angle spans 97.5–117.9° against an ideal 111.2 ± 2.8°, and the C*α*–C*β* bond spans 1.427–1.662 Å (1st–99th percentile) against an ideal 1.521 ± 0.020 Å. Rebuilt structures therefore start with strain at the C*β* stereocentre, which minimisation relieves; this strain is a plausible reason why the chirality restraint is needed. Side chains are rotated about C*α*–C*β* in a 30° scan with an eclipsing cost, to minimise a soft steric penalty that includes virtual H*α* and H*β* atoms. Apart from the generative model and the plane-rotation network, nothing is fitted: the *χ*1 repack is a steric scan, and the chirality restraint and quality filters are fixed rules.

### Search procedure

In each search cycle, up to 20 parent structures each give rise to 3 candidate structures (60 candidates). After a quick check of the C*α* trace, 20 candidates are chosen and minimised. Kept minima join a pool of at most 20 structures from which the next parent structures are drawn; the best structures are always retained in the pool. For the folded domains, candidates within 0.5 Å C*α* RMSD of a structure from an earlier cycle are removed as near-duplicates before minimisation. Runs last 150 or 300 cycles, with five independent runs per condition. The random seed of a run fixes only its first cycle: minimisation and GPU arithmetic are not bitwise reproducible, and every later cycle depends on which structures were kept, so runs with the same seed number in different conditions are not paired. The corrected procedure is version 1.2.0 of the code (the repository records the version and file checksums of the code used for the runs; Data and code availability), and all runs reported here use it, except the study of three further schemes in Supplementary Note 2 (switching between guidance schemes, a ladder of conditioning temperatures and lags, and go-with-the-winners splitting), which used a later version whose only change to the generation step is an option for conditioning groups of candidates separately, off unless a scheme switches it on. Every run used the planar-peptide backbone rebuild with *χ*1 repacking, the projection of the C*α* trace onto the distance ranges, the chirality restraint and the filter against inverted centres. In the protein runs the Ramachandran quality filter was evaluated on a grid without periodic wrapping of the dihedral angles, and the segment-distance variables were standardised to zero mean and unit variance, as in the earlier procedure; the run configurations record these settings.

### Enhanced-sampling guidance of the generative model

Guidance is optional and is built only from the start structure’s contacts, secondary-structure elements or soft modes, or from the requested condition. It enters the search in two places.

i. **Force on the structure being generated.** The model builds each move in 20 refinement steps (The generative model, below). At each of them, its current estimate of the displaced structure is passed through the collective-variable functions, and the gradient of the guidance energy with respect to the C*α* coordinates moves that estimate. All guidance terms (the excluded-volume term, an OPES bias, a condition restraint) act together, each with its own strength, at every step. Each term moves the estimate by −*λ* · min(|*g*|, 1) · *g/*|*g*|, where *g* is the gradient of that term’s energy and *λ* its strength. Whenever |*g*| ≥ 1, the step has fixed length *λ* along the gradient, and the magnitude of the energy drops out. The runs record |*g*| per cycle, and in the runs reported here it is almost always above 1 (every seventh cycle record of the runs of Figs. 3 and 4, about 2,000 records). For the OPES bias the per-cycle mean is 47 (range 17–75) and never below 1; for the excluded-volume term it is of order 10^3^; for the condition restraints it is 1.6–27, depending on the variable, and falls below 1 in 0–20% of cycles for the looser variables. This has two consequences for the parameters given below. The depth and temperature of the OPES bias (Δ*E*, *γ*, *kT* ) set the direction of its force and the weights used to choose parent structures, but not the size of the step taken during generation. The condition restraint acts during generation as a push of near-constant length *k* whenever the variable lies outside the requested window, largely independent of how far outside it lies; its softness enters only the choice of parent structures and the cycles in which |*g*| falls below 1.
ii. **Choice of parent structures.** The structures from which the next cycle’s candidates are generated are drawn by the guidance scheme instead of uniformly.

#### History-dependent bias (OPES-explore)

The bias is adapted from OPES-explore [8, 9] to a population of minimised structures: every kept structure deposits one Gaussian kernel in collective-variable space (kernel widths shrink with the number of depositions down to a minimum width, and nearby kernels are merged). The bias is *V_n_*(*s*) = (*γ* − 1)*kT* ln(*p_n_*(*s*)*/Z_n_* + *ε*), where *s* is the vector of collective variables, *p_n_* the kernel density of all kept structures, *Z_n_* its mean over kernel centres, *ε* = exp(−Δ*E/*((*γ* − 1)*kT* )) and *γ* = Δ*E/kT* , with Δ*E* = 15 kJ/mol and *kT* = 2.49 kJ/mol (300 K), so that *γ* ≈ 6.0. The next parent structures are drawn without replacement with probability ∝ exp(−*V* (*s*)*/kT* ), and the gradient of *V /kT* acts on the structure being generated with strength *λ* = 0.1. The collective variables are defined from the start structure’s elements; for FF they are the helix-4 *i* → *i* + 3 helical-contact count, the native-contact fraction between helix 4 and helices 1–3, and the helix 4–helix 1 centre distance. *V* measures how densely the kept minima already populate a region of these variables; it is computed from an unweighted density of minimised structures and gives no free-energy estimate.

#### Condition restraint

A requested window lo ≤ *s* ≤ hi on a collective variable *s* enters as the flat-bottomed energy 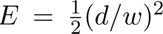, where *d* is the distance of *s* outside the window and *w* a softness parameter; *E* is zero inside the window. Its gradient acts on the structure being generated with strength *k* = 0.5 for the six distance windows (four Ala12 end-to-end windows, including the negative control, and two EnHD centre-distance windows) and *k* = 0.3 for the eight contact-count and contact-fraction windows. The softness *w* is 1.5 Å for the Ala12 end-to-end windows, 1.0 in the units of the variable for the EnHD centre distances and the FF helical-contact count, and 0.15 for the seven native-contact-fraction windows. The AAPAA condition, a cis peptide bond (*ω* < 30°), has no gradient (*k* = 0) and acts only through the choice of parent structures. Parent structures are chosen by closeness to the window. In the pre-specified scheme of Fig. 4 a history-dependent bias on the start-structure variables (parameters as above) is added; the component-removal runs drop either this bias or the condition restraint. A structure satisfies the condition only if its variable lies within [lo − tol, hi + tol] after minimisation with the chirality restraint alone, with tol = 0.5 Å for the Ala12 end-to-end and EnHD centre-distance windows, 0.3 contacts for the FF helical-contact count and 0.03 for the native-contact-fraction windows.

#### Other guidance schemes tested

A summed multi-variable OPES bias, soft-mode OPES, minima hopping with energy-landscape paving [30, 31], REAP selection [32], a Deep-LDA learned collective variable [33] refitted on the run’s own structures, a scheme that switches between guidance schemes during a run, a ladder of conditioning temperatures and lags, and a go-with-the-winners splitting scheme are described in Supplementary Note 2 and Supplementary Table 1. In the summed multi-variable bias, a one-dimensional OPES bias is built on each variable of a panel and the biases are added, *V* = Σ*_i_ V_i_*; parallel-bias metadynamics [34] combines them instead as *V* = −*kT* ln Σ*_i_* exp(−*V_i_/kT* ). With the 7–9 variables of our panels and 15 kJ/mol per variable, the summed form reaches about −105 kJ/mol in unvisited regions, where the parallel-bias combination (with *kT* at 300 K) reaches about −20 kJ/mol, and it makes the weights used to choose parent structures far more peaked. Some schemes act only on the choice of parent structures (REAP, minima hopping); the others also act on the structure being generated. No replica exchange was used inside the search.

#### Control searches without the generative model

Soft-mode candidates combine the ten softest positive-curvature modes of the amber14/GBn2 Hessian of the start structure, condensed to the C*α* atoms. The Hessian is computed once, and the two negative-curvature modes of FF are skipped. The modes are rotated into the frame of the parent structure, and their coefficients *c_j_* are drawn from a normal distribution of variance 1*/µ_j_*, where *µ_j_* is the eigenvalue of mode *j*. Elastic-network candidates use 20 modes of a 15-Å elastic network [35] built on the parent structure. Both are scaled to a target RMS displacement drawn from the model’s own distribution of C*α* RMSD per move for the same system, with three corrective passes after bond restoration (realised and target steps agree to within 1%). In a pre-specified follow-up on EnHD the targets were multiplied by 2 and 3.

#### Structural classes and the reference weight W

Classes were defined from the start structure’s own elements before the runs (definitions in Results; DSSP [36], backbone hydrogen bonds and C*α* contacts). A run reaches a class when it produces at least 20 structures of the class, restraint-held structures excluded; the time to reach it is the cycle and cumulative wall-clock time at which the 20th such structure appears. For Ala12, W is the fraction of the reference population, from converged replica-exchange Monte Carlo in the same force field (Supplementary Note 1), that falls in the conformational classes visited, with classes defined from helical and non-helical residues. After the runs, the FF counts of Fig. 3a were checked for near-duplicates by clustering the minimised structures of each run by C*α* RMSD. At 0.25, 0.5 and 0.75 Å no structure is removed from either condition at either horizon, as expected, because the search already discards candidates within 0.5 Å of a structure from an earlier cycle; at 1.0 Å the FF counts fall by less than 1%, and neither enrichment ratio changes to two significant figures. No class count of the unguided runs changes at 0.5 Å, and whether a run reaches a class is unchanged at every radius. This check was made after the runs (Supplementary Note 8).

#### Pre-specification, statistics and cost

The protocol of each study was written before its production runs, and deviations from it were recorded; the exceptions are named in Supplementary Note 8, and the protocols and deviation logs are available from the author on request. Each condition was run five times independently; we report every run, the median as the typical run and the range over the five runs. GPU time is the wall-clock time of the search on NVIDIA V100 GPUs, and costs per study are given in Supplementary Note 7.

#### The generative model

The model proposes how the backbone of a given structure moves over a time lag *τ* . It was trained on molecular dynamics trajectories of ATLAS [37] and mdCATH [38] proteins, all public all-atom simulations from other groups: 1,938 ATLAS chains (100 ns at 300 K each) and, in the first training stage only, 1,000 mdCATH domains simulated at 320–450 K. No simulation of our own entered the training. A structure is represented by one local frame (N, C*α* and C) per residue, and the model generates, for every residue, the rigid-body displacement of its frame after *τ* , conditioned on *τ* and on a temperature label; side chains, solvent and the orientation of the peptide planes are not modelled and are rebuilt and checked afterwards. The model is a denoising-diffusion probabilistic model [12] (cosine noise schedule [39]): each move is generated in 20 reverse-diffusion steps, each of which refines an estimate of the displaced structure, with a soft excluded-volume (Weeks–Chandler–Andersen) term applied at every step. It was fitted to pairs of frames of the same trajectory separated by lags between 0.1 and 50 ns, in three stages: (1) ATLAS and mdCATH, lags of 2, 5 and 10 ns; (2) ATLAS only, a test of a geometric penalty on the C*α* trace, which was not kept; (3) ATLAS only, lags widened to 0.1–50 ns, which gave the parameters used. The network is a graph network over the 12 nearest C*α* neighbours of each residue, and training the parameters used took about 7.3 GPU-hours. The trained parameters are deposited at https://doi.org/10.5281/zenodo.24664747, where the file size and checksum are recorded. Representation, network, training data and training stages are described in full in Supplementary Note 9. The same trained parameters were used for every system and every guidance scheme, and versions retrained on single proteins were not used; the control searches of Fig. 5 use no model. In this work the model only proposes moves, and a structure is reported only if the force field holds it as a local minimum that passes the quality filters.

#### Overlap of the test systems with the training data

We compared each start sequence with every training sequence by local alignment (Table 1); for FF, SH3, EnHD and GB3 a BLOSUM62 alignment gave the same picture. The plane-rotation network of the rebuild was fitted to X-ray chains that include a GB3 X-ray structure (1IGD [40]); it sees only local C*α* geometry and the positions of Gly and Pro, and learns local covalent geometry only.

#### How the model is used in the search

Each candidate structure is generated in successive moves of *τ* = 200 ps: two moves for the folded domains (FF, Fyn SH3, EnHD, GB3), and five for the peptides (Ala5, AAPAA, Ala12) and for T4 lysozyme. Each move uses 20 reverse-diffusion steps with the excluded-volume term, and the model is conditioned on a temperature label of 375 K. The label is a setting of the generator and makes no statement about the simulated temperature; it lies in the range the model saw only in stage 1 (mdCATH). In unguided runs on the three domains with labels of 300, 375 and 450 K, all three classes were reached in all five runs within 300 cycles, except the engrailed homeodomain at 375 K, which was reached in four of five; the protocol had fixed agreement to within one run as the criterion, so this counts as agreement. The label changed the speed (median cycle of the twentieth FF class member 214, 156 and 42; SH3 111, 15 and 20), and at 150 cycles FF is reached in 1, 2 and 4 of five runs. The restraint-held fraction rises with the label (FF 5.3, 8.2 and 10.6%; SH3 7.5, 9.0 and 12.3%; EnHD 2.5, 3.8 and 5.3%) and stays below 20% everywhere.

#### Methods tried during development

The present procedure grew out of one that relaxed every candidate structure by short molecular dynamics; this and the other methods tried and dropped during development are described in Supplementary Note 1, and the three attempts at self-training in Supplementary Note 3.

## Data and code availability

Code: https://github.com/qshao/ES-DLMM (MIT licence), released as the Python package dlmm; it contains the method, the class and condition evaluators and the guides to install and run it, and does not contain the figure scripts. This public repository is the reference for the code. The corrected procedure used for the results is version 1.2.0 of the code, and the repository records the version and file checksums of the code used for the runs; the later version used for the three further schemes of Supplementary Note 2 differs from it only by the option for conditioning groups of candidates separately described in Methods (Search procedure). Model parameters: https://doi.org/10.5281/zenodo.24664747 (CC BY 4.0). Training data (ATLAS [37], mdCATH [38]) are available from their providers and are not redistributed. Comparison trajectories are available from the author on request.

## Acknowledgements

This work was supported by the National Science Foundation (award 2434170) and the National Institutes of Health (grant 5R01LM014510). The computations were performed on the high-performance computing resources of the University of Kentucky Center for Computational Sciences.

## Author contributions

Q.S. conceived the study, performed the work and wrote the manuscript.

## Supplementary Information

Supplementary Information for: Guiding a generative model of protein motion with enhanced-sampling methods (Q. Shao).

Terms used below. *Unguided generation*: the search without any guidance. *Guidance scheme*: an enhanced-sampling bias or restraint that guides the generative model through a gradient on the structure the model is about to produce, through the choice of parent structures, or both. *History-dependent bias*: the OPES-explore bias built from the kept structures of the run. *Condition restraint*: a flat-bottomed restraint that requests a structural feature. *Start structure*: the native structure from which every run begins. *Parent structure*: a kept structure from which the candidates of the next cycle are generated. *Run*: one independent search from the start structure (five per condition). *Cycle*: one round of 60 candidate structures from up to 20 parent structures, of which 20 candidates are minimised. *Reached*: a run produced at least 20 structures of a structural class, restraint-held structures excluded. *Restraint-held*: a kept structure whose minimum rests partly on the chirality restraint (restraint energy > 0.01 kJ/mol). *Quality filters*: the physical checks a minimised structure must pass to be kept (Methods). *Q*: native-contact fraction.

## Supplementary Note 1. Development history: methods tried and dropped

The present procedure grew out of one that relaxed every candidate structure by short molecular dynamics (MD refinement). Each entry below states what was tried and why it was kept or dropped. Several entries were judged on development proteins that are not test systems of this paper.

- **MD refinement after each candidate structure.** Each candidate was relaxed by a short MD run before it was kept. The refined frames stayed within 0.1–0.2 Å of the minimised candidate in the plane of the two collective variables used to track exploration, so minimisation alone gave the same structures and the MD step was removed. Refinement frames were never counted as new conformations.
- **Reseeding the search from its own outputs without structural filters.** The fold collapsed within 2–6 cycles, and 38–97% of frames had non-native cis peptides. This led to the filters on retained core secondary structure and on local stereochemistry.
- **Four-site-per-residue coarse model, and per-protein two- and four-bead models.** On one development protein the four-site rebuild passed the quality filters no more often than the C*α* rebuild (61% vs 75%, p = 0.18); on a second it was slightly better (p = 0.06). An earlier per-protein four-bead diffusion model produced no valid structures because its backbone dihedrals were unphysical. The single generative model of C*α* frames replaced these models.
- **Retraining inside the search.** Low-rank retraining on each cycle’s output drove the search toward compact, misfolded structures (about 97% of the retraining data was misfolded), and it was removed; per-protein retrained parameters from that period are not used here.
- **Self-training on verified structures (three pre-specified attempts).** Summarised in Supplementary Note 3.
- **Rebuilding all-atom structures from a C***α* **candidate.** This change defines the corrected procedure (version 1.2.0 of the code). The first rebuild translated each template residue rigidly to its new C*α*. The C–N distances across peptide bonds were then 3–7 Å, and during minimisation 57.9% of 127,885 kept structures of the earlier procedure acquired at least one inverted stereocentre; the force field has no term that resists the flip. The correction has three parts: (i) a one-sided restraint on the signed volume of every stereocentre during minimisation (the chirality restraint), which is zero for any L centre and so leaves a healthy minimum where it is; (ii) a filter that rejects any structure with an inverted centre; (iii) the planar-unit rebuild (Methods, All-atom rebuild), with a *χ*1 steric repack and projection of the C*α* trace onto observed distance ranges. Three alternatives were tested and not adopted: frames taken directly from the generative model (C–N distances across peptide bonds 0.5–4 Å from ideal), a joint refinement of all plane rotations (larger C and O errors on X-ray structures set aside from training), and extra pre-relaxation or side-chain relaxation stages before minimisation (no fewer inversions). All results reported here use the corrected procedure.
- **Moves along elastic-network and soft vibrational modes, without the generative model.** Kept as step-matched control searches (Supplementary Note 4).
- **Replica-exchange Monte Carlo of Ala5, AAPAA and Ala12.** Kept only as the converged reference in the same force field against which the reference weight W of the peptide searches is measured (Results); it is not part of the search.

## Supplementary Note 2. Enhanced-sampling guidance schemes tested (Supplementary Table 1)

All guidance schemes act on the model through two choices: which kept structures become parent structures, and, for most of them, a guidance gradient on the structure the model is about to produce. None of them runs MD or uses replica exchange (the ladder of conditioning temperatures changes only the model’s conditioning labels), and the bias of each serves only to steer the search and gives no free-energy estimate. Outcomes are given for the classes defined in Results: the FF helix-4-loss class, Fyn SH3 *β*5 detached, the EnHD 1ZTR helix arrangement and the EnHD helical loop 25–27, and, for extended Ala12, the reference weight W. A scheme met the criterion if it reached a class in at least 4 of 5 runs where unguided generation reached it in at most 1 of 5, or if it reached the class in at least 4 of 5 runs at least twice as fast, with non-overlapping ranges over the five runs, runs that did not reach the class counting as never reaching it. All runs used the corrected procedure, except the study of switching between schemes, a ladder of conditioning temperatures and go-with-the-winners splitting (Methods, Search procedure); each condition had five runs of 150 or 300 cycles.

**Supplementary Table 1.** Guidance schemes and their outcomes.

| **Guidance scheme** | **What it does** | **Collective variable** | **Tested on** | **Outcome under the pre-specified criterion** | **Run batch** |
|---|---|---|---|---|---|
| OPES-explore, built on start-structure variables | A history-dependent bias on the density of structures already found, *V* = (*γ* − 1)*kT* ln *p*. It weights the choice of parent structures and guides generation through the structure the model is about to produce (strength 0.1). | Contacts, helix counts and element distances defined from the start structure (e.g. FF helix-4 i→i+3 count, helix-4 docking contacts) | FF, SH3, EnHD (150 and 300 cycles); Ala peptides | No protein class was reached sooner or in more runs than with unguided generation. On FF a typical guided run gave 55 times more helix-4-loss structures than a typical unguided run at 150 cycles (995 against 18) and about 13 times more at 300 cycles (1,853 against 145); summed over the five runs of each condition the ratios are 16.6 and 10.0, and unguided generation reached the class in 5 of 5 runs by 300 cycles. Clustering the minimised structures at 0.5–1.0 Å C*α* RMSD changes the FF counts by less than 1%. On extended Ala12, half of the reference weight was covered after 16 cycles against 66. | First pre-specified test; 300-cycle continuation |
| Summed multi-variable OPES bias (Methods) | One one-dimensional OPES bias per variable of a panel of secondary-structure-element variables, the biases added (*V* = ∑<sub>*i*</sub> *V<sub>i</sub>*); far more peaked parent-selection weights than the parallel-bias combination (Methods) | Generic element panel | FF, SH3, EnHD; T4L L99A | FF: class reached in 4 of 5 runs against 2 of 5 for unguided generation at 150 cycles (the reach criterion needs at most 1 of 5 for unguided generation); the first 20 structures came after 29–55 cycles in the four runs that reached it, against 70 and 125 for the two unguided runs, which meets the speed criterion only if runs that did not reach the class are ignored. SH3: 5 of 5 runs, as unguided generation. EnHD: 1ZTR helix arrangement in 1 of 5 runs against 4 of 5; helical loop 25–27 in 5 of 5, as unguided generation. On T4L neither it nor unguided generation reached the helix-E-loss classes. The criterion was not met. | Summed-bias test; 300-cycle continuation |
| Soft-mode OPES | OPES on projections onto the 10 softest modes of the C*α*-condensed Hessian of a reference structure, recomputed during the run | Soft-mode amplitudes | FF, SH3, EnHD | Slower than unguided generation on SH3 and EnHD; the FF soft-mode variables barely moved at strength 0.1. The criterion was not met, and the scheme was dropped. | First pre-specified test |
| Condition restraint | Flat-bottomed restraint on a chosen variable, applied as a gradient during generation; parent structures chosen by closeness to the condition; in the full scheme a history-dependent bias on other variables is added. The condition is judged after unrestrained minimisation. | The variable being asked for | 14 conditions on peptides and domains besides the negative control (12 in the main group, 2 flagged conditions) | 9 of 12 conditions of the main group met the criterion (3.6–9.8 times the rate per GPU-hour of keeping the qualifying structures of unguided generation). Details in Supplementary Note 6 and Supplementary Table 2. | Asking for a structural feature (Fig. 4) |
| Minima hopping with energy-landscape paving | History of visited minima (energy plus a C*α* distance fingerprint) with feedback that lowers the weight of revisited minima | None | FF, EnHD, Ala12 | Its structures stay close to the start (EnHD median C*α* RMSD 6.9 Å against 12.0 Å): 1ZTR helix arrangement in 4 of 5 runs, as unguided generation; helical loop 25–27 in 0 of 5 against 5 of 5. FF: 3 of 5 runs, with 0.7 times the class members of unguided generation. The criterion was not met, before or after tuning. | Minima hopping, REAP, Deep-LDA; tuned schemes |
| Selection of the least-visited structures (REAP) | Parent structures chosen by how little their region of collective-variable space has been visited, with the reward updated as the run proceeds; no gradient during generation | Generic variables | FF, EnHD, Ala12 | Met the speed criterion on Ala12 (half of the reference weight after 18 cycles against 66), as OPES built on start-structure variables. Did not meet it on the protein classes (FF 4 of 5 runs against 2 of 5; EnHD 1ZTR helix arrangement 1 of 5 against 4 of 5; helical loop 25–27 5 of 5 as unguided generation, first 20 structures after 53 against 67 cycles). After tuning (label 400 K): 0 of 5 runs reached the 1ZTR helix arrangement, against 4 of 5 for unguided generation at the standard label. | Minima hopping, REAP, Deep-LDA; tuned schemes |
| Learned collective variable (Deep-LDA) + OPES | Fisher discriminant refitted on clusters of the structures found so far, used as the OPES variable | Learned during the run | FF, EnHD, Ala12 | FF class reached in 5 of 5 runs against 2 of 5, with overlapping speed ranges; EnHD 1ZTR helix arrangement in 4 of 5, as unguided generation; Ala12 speed ranges overlapping. The criterion was not met. | Minima hopping, REAP, Deep-LDA |
| Switching between schemes; a ladder of conditioning temperatures and lags; go-with-the-winners splitting | A scheme that switches between five guidance schemes during the run according to how often each has produced class members; a ladder of (temperature, lag) conditionings applied per group of candidates with validity feedback; go-with-the-winners selection on a progress variable | Progress variable defined from the start structure (splitting only) | FF, EnHD, Ala12 | The switching scheme settled on whichever scheme first produced class members in a given run. On FF the ladder of conditioning temperatures meets the speed criterion only if runs that did not reach the class are ignored; the criterion was not met on any class. | Switching, ladder and splitting |
| Tuned schemes other than OPES | Each of six schemes tuned one factor at a time on Ala12, AAPAA and GB3, then tested unchanged on FF, EnHD and SH3 | Generic variable sets | FF, EnHD, SH3 | Only minima hopping and REAP changed from their defaults. Neither met the criterion on any class against unguided generation at the standard 375 K label; five schemes run at their default settings on SH3 did not either (unguided generation reaches that class in 5 of 5 runs). | Tuned schemes |

## Supplementary Note 3. Self-training on verified structures (three pre-specified attempts)

Question: does retraining the generative model on pairs of its own verified minima (a kept structure and the minimum generated from it) improve the validity of its candidates on proteins not used for retraining, without shrinking what it explores? Retraining adjusted a small number of added parameters (low-rank adapters) on FF and GB3; the systems not used for retraining were SH3, EnHD and extended Ala12; each system had five runs of 150 cycles. Shrinking of the search was tracked by four contraction measures relative to the model before retraining, comprising six quantities: (1) the median C*α* RMSD between a generated structure and its parent structure; (2) the mean pairwise C*α* RMSD of kept structures; (3) the radius-of-gyration distribution (median and 5th–95th-percentile width) and the median end-to-end distance; and (4) the number of structural clusters.

- **Attempt 1** (25% verified pairs, label 400 ps / 375 K). It met 4 of 7 pre-specified measures on the proteins not used for retraining but shrank the search on SH3: generated step 1.69 *→* 1.07 Å, mean pairwise C*α* RMSD 8.35 *→* 4.78 Å, clusters 1,612 *→* 458. Stopped after one iteration.
- **Attempt 2** (10% verified pairs, with two controls: the same recipe trained on molecular-dynamics frame pairs from ATLAS with no verified pair, and on pairs that had not passed verification). The control without verified pairs reproduced the gains of attempt 1 and shrank the search more (SH3 generated step 1.02 Å, against 1.29 Å for verified pairs and 1.69 Å before retraining). Verified pairs met none of the validity measures on the proteins not used for retraining and beat the control in none of 6 pairwise comparisons on the validity and exploration endpoints (these are distinct from the six contraction quantities above).
- **Attempt 3** (the pair label changed to the 200 ps / 375 K that the search actually uses). The control without verified pairs shrank the search as much as with the old label (first contraction measure on SH3 0.58 against 0.61, relative to the model before retraining; FF 0.58 against 0.64; GB3 0.54 against 0.59). The model retrained on verified pairs met none of the validity measures on the proteins not used for retraining.
- **Across the three attempts.** No gain from verified structures was found that did not also do harm elsewhere. The cause of the shrinking is not established; it is neither the size of the training displacements (attempt 2) nor the label (attempt 3). Cost: 24.9, 64.6 and 66.5 V100 GPU-hours.

## Supplementary Note 4. The generative model versus searches along soft modes

Both control searches used the identical search, rebuild, minimisation and quality filters; only the source of candidate structures changed (Methods, Control searches without the generative model). Step sizes were matched to the model’s per-system distribution of C*α* RMSD per move (medians 1.80 Å for GB3, 2.62 Å for FF, 1.70 Å for SH3 and 2.41 Å for EnHD), and realised and target steps agreed to within 1% in every run.

### Classes reached (runs of 5, 150 cycles)

GB3: all three searches reached the helix-displaced and the hairpin-cracked class in 5 of 5 runs. For the FF helix-4-loss class the model reached 2 of 5 runs (5 of 5 at 300 cycles) and both mode-based searches 5 of 5, so the comparison does not test the model at this horizon. The SH3 *β*5-detached class was reached in all runs with the model and the elastic network and in 4 of 5 with soft modes, with 8–14 times more class members per run from the model. On EnHD the 1ZTR helix arrangement appeared in 4 of 5 model runs and in no run of either control, and the helical loop 25–27 in 5 of 5 model runs against 0 of 5 (soft modes) and 2 of 5 (elastic network). Of 12 pre-specified comparisons, the model added a class in 3 (all EnHD) and was ahead without meeting the criterion in 1 (EnHD loop against the elastic network); the controls were ahead in 2 (FF), and none met the criterion in favour of the controls.

### Kept and restraint-held structures

Fraction of minimised candidates kept, as per-system medians of five runs: generative model 0.96–1.00 (single runs 0.83–1.00), soft modes 0.56–0.72 and elastic network 0.40–0.59 (single runs of the two mode-based searches 0.34–0.83). Restraint-held fraction of kept structures, as per-system medians: generative model 0.038–0.138 (the upper value is GB3, single runs 0.124–0.147), soft modes 0.175–0.344, elastic network 0.109–0.262. No run produced an inverted centre. The kept structures of the soft-mode search lie more in the start structure’s soft modes than those of the generative model (fraction of squared displacement in the ten softest modes 0.64–0.78 against 0.33–0.59; isotropic expectation 0.05–0.06).

### Larger steps on EnHD (pre-specified follow-up)

At 2*×* and 3*×* the model’s step (median 4.8 and 7.2 Å), neither control reached the 1ZTR helix arrangement in any run, nor the helical loop in more than 1 of 5. Median kept fraction: soft modes 0.18 and 0.08, elastic network 0.45 and 0.13. Median restraint-held fraction: soft modes 0.31 and 0.37, elastic network 0.38 and 0.56. These searches kept 147–797 structures per run that were not restraint-held, against a median of 2,830 for the generative model, so part of the absence may reflect fewer structures. Only these two step factors and only EnHD were tested.

## Supplementary Note 5. GB3: residual dipolar couplings

RDCs were fitted with one alignment tensor per medium. **Positive controls.** For the deposited 2OED structure the N–H RDC quality factor *Q*_RDC_ is 0.039; shifting the residue labels by *±*1 raises it to 1.22 and 0.94. After force-field minimisation the native start gives *Q*_RDC_ = 0.216 and the X-ray structure 1IGD 0.240, because minimisation rotates the N–H vectors by a median of 6.5°. A minimised native structure therefore sets a reference value of about 0.22–0.24, fixed before any search structure was scored. The pre-specified band for the minimised native (0.03–0.20) was missed by 8% and widened to 0.03–0.25 before any search structure was read. **Search structures.** Fitted with equal weights to the search structures of the five GB3 runs that keep native-like contacts, the RDCs give *Q*_RDC_ = 0.456, above the value of the minimised native, as expected for strained minima. For the displaced classes the fitted alignment tensor is far larger than for the native (*|D_a_|* 43–80 Hz against 12 Hz), so *Q*_RDC_ cannot be read for them. This is a consistency check of the dominant, native-like state and carries no information on the structure or population of the minor states.

## Supplementary Note 6. Asking for a structural feature: conditions, components and replication

**Supplementary Table 2.**
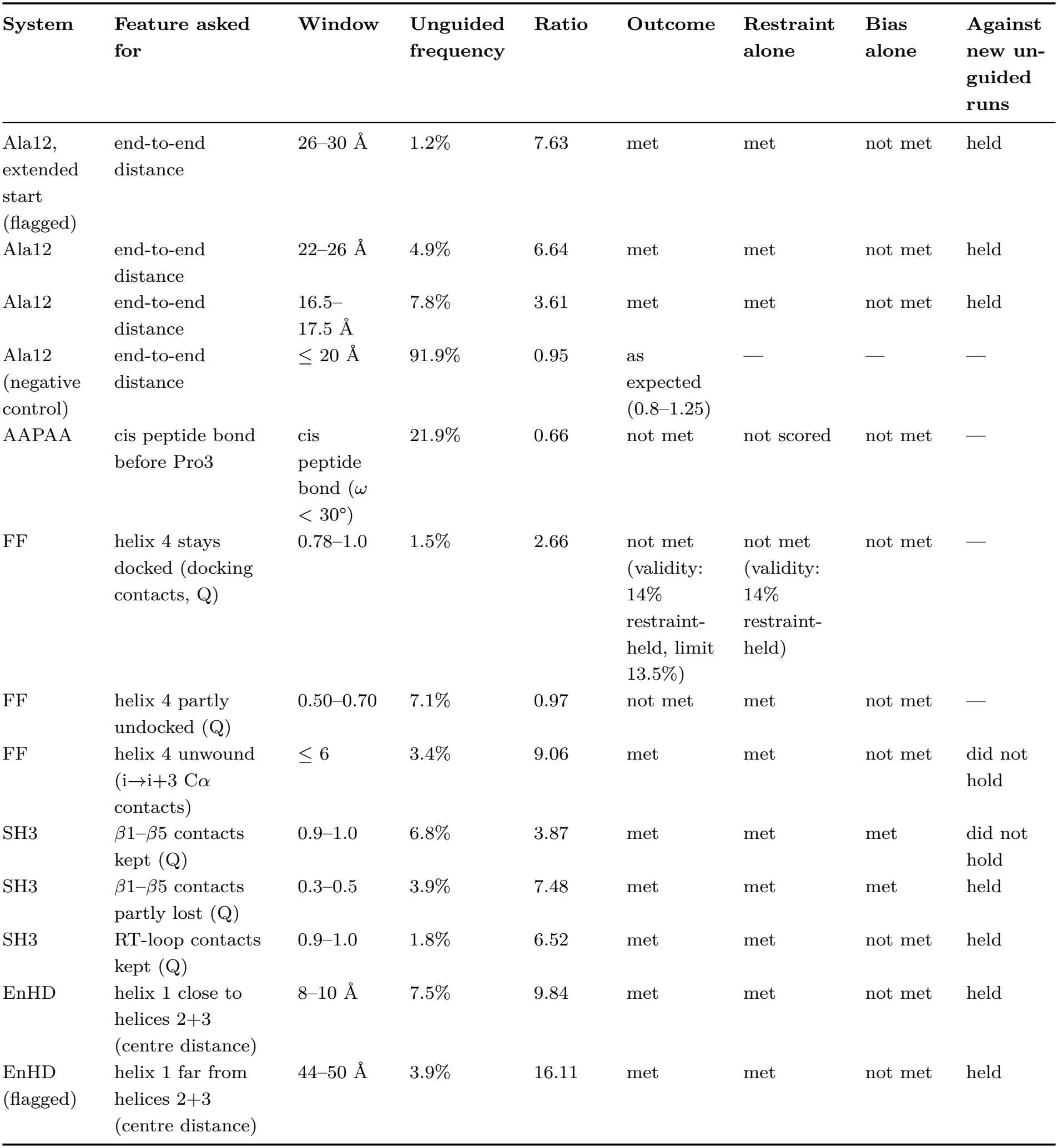
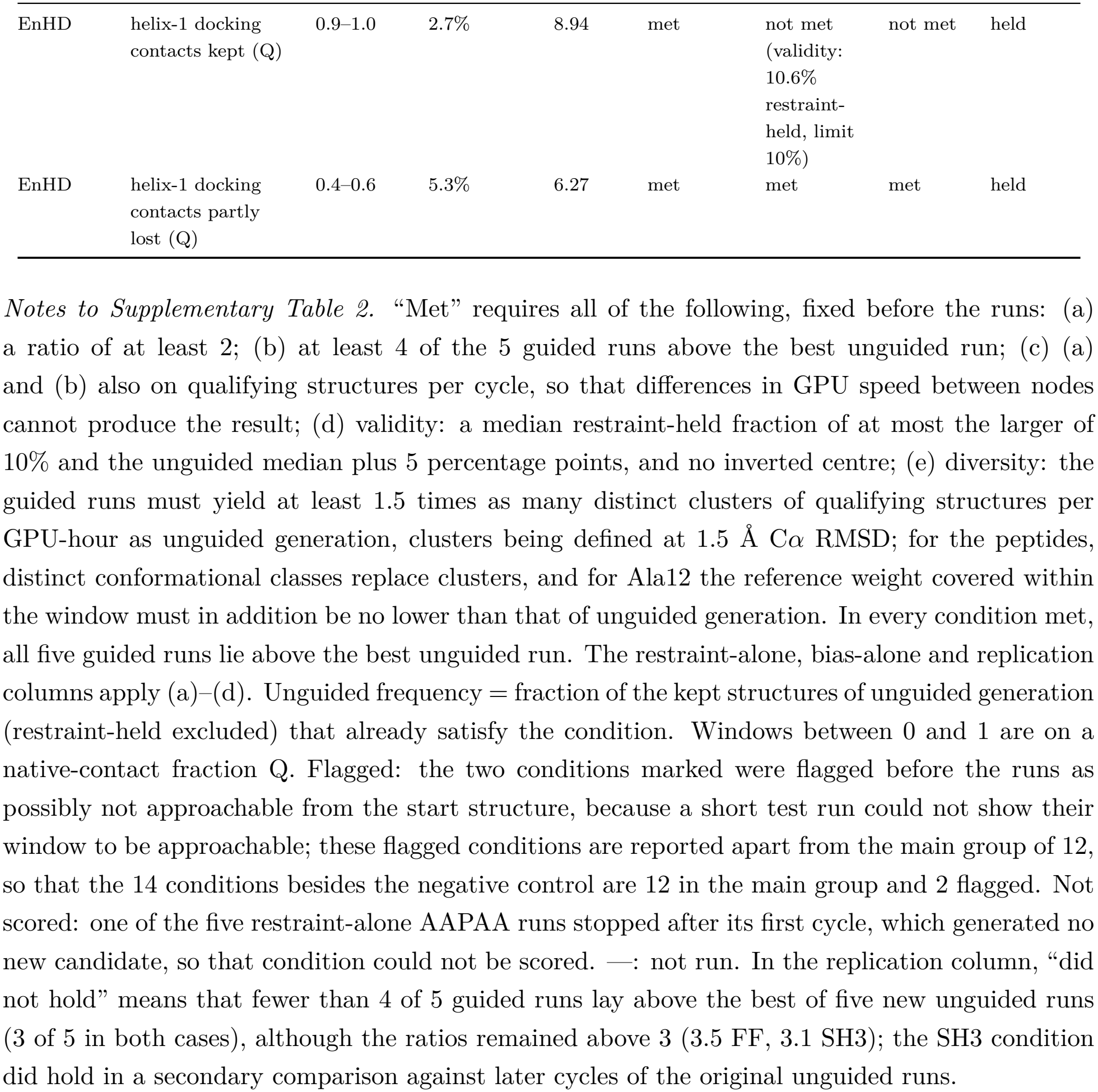
The 14 pre-specified conditions besides the negative control, and the negative control. Ratio = qualifying structures per GPU-hour (restraint-held structures excluded) with the condition restraint, median of five guided runs, divided by the median of five unguided runs whose qualifying structures are kept. Ratios are given to two decimals in this table and to two significant figures in the main text. Definitions are given below the table.

| **System** | **Feature asked for** | **Window** | **Unguided frequency** | **Ratio** | **Outcome** | **Restraint alone** | **Bias alone** | **Against new un-guided runs** |
|---|---|---|---|---|---|---|---|---|
| Ala12, extended start (flagged) | end-to-end distance | 26–30 Å | 1.2% | 7.63 | met | met | not met | held |
| Ala12 | end-to-end distance | 22–26 Å | 4.9% | 6.64 | met | met | not met | held |
| Ala12 | end-to-end distance | 16.5–17.5 Å | 7.8% | 3.61 | met | met | not met | held |
| Ala12 (negative control) | end-to-end distance | ≤ 20 Å | 91.9% | 0.95 | as expected (0.8–1.25) | — | — | — |
| AAPAA | cis peptide bond before Pro3 | cis peptide bond (ω < 30°) | 21.9% | 0.66 | not met | not scored | not met | — |
| FF | helix 4 stays docked (docking contacts, Q) | 0.78–1.0 | 1.5% | 2.66 | not met (validity: 14% restraint-held, limit 13.5%) | not met (validity: 14% restraint-held) | not met | — |
| FF | helix 4 partly undocked (Q) | 0.50–0.70 | 7.1% | 0.97 | not met | met | not met | — |
| FF | helix 4 unwound (i→i+3 Cα contacts) | ≤ 6 | 3.4% | 9.06 | met | met | not met | did not hold |
| SH3 | β1–β5 contacts kept (Q) | 0.9–1.0 | 6.8% | 3.87 | met | met | met | did not hold |
| SH3 | β1–β5 contacts partly lost (Q) | 0.3–0.5 | 3.9% | 7.48 | met | met | met | held |
| SH3 | RT-loop contacts kept (Q) | 0.9–1.0 | 1.8% | 6.52 | met | met | not met | held |
| EnHD | helix 1 close to helices 2+3 (centre distance) | 8–10 Å | 7.5% | 9.84 | met | met | not met | held |
| EnHD (flagged) | helix 1 far from helices 2+3 (centre distance) | 44–50 Å | 3.9% | 16.11 | met | met | not met | held |
| EnHD | helix-1 docking contacts kept (Q) | 0.9–1.0 | 2.7% | 8.94 | met | not met (validity: 10.6% restraint-held, limit 10%) | not met | held |
| EnHD | helix-1 docking contacts partly lost (Q) | 0.4–0.6 | 5.3% | 6.27 | met | met | met | held |

*Notes to Supplementary Table 2.* “Met” requires all of the following, fixed before the runs: (a) a ratio of at least 2; (b) at least 4 of the 5 guided runs above the best unguided run; (c) (a) and (b) also on qualifying structures per cycle, so that differences in GPU speed between nodes cannot produce the result; (d) validity: a median restraint-held fraction of at most the larger of 10% and the unguided median plus 5 percentage points, and no inverted centre; (e) diversity: the guided runs must yield at least 1.5 times as many distinct clusters of qualifying structures per GPU-hour as unguided generation, clusters being defined at 1.5 Å Cα RMSD; for the peptides, distinct conformational classes replace clusters, and for Ala12 the reference weight covered within the window must in addition be no lower than that of unguided generation. In every condition met, all five guided runs lie above the best unguided run. The restraint-alone, bias-alone and replication columns apply (a)–(d). Unguided frequency = fraction of the kept structures of unguided generation (restraint-held excluded) that already satisfy the condition. Windows between 0 and 1 are on a native-contact fraction Q. Flagged: the two conditions marked were flagged before the runs as possibly not approachable from the start structure, because a short test run could not show their window to be approachable; these flagged conditions are reported apart from the main group of 12, so that the 14 conditions besides the negative control are 12 in the main group and 2 flagged. Not scored: one of the five restraint-alone AAPAA runs stopped after its first cycle, which generated no new candidate, so that condition could not be scored. —: not run. In the replication column, “did not hold” means that fewer than 4 of 5 guided runs lay above the best of five new unguided runs (3 of 5 in both cases), although the ratios remained above 3 (3.5 FF, 3.1 SH3); the SH3 condition did hold in a secondary comparison against later cycles of the original unguided runs.

### Components

The condition restraint alone, with parent structures still chosen by closeness to the condition, met the criterion in 11 of 13 scorable conditions; the history-dependent bias alone met it in 3 of 14. Without the bias, the number of qualifying structures per GPU-hour was matched or raised in 11 of 13 conditions (1.0–9.9 times the full scheme; 0.77 and 0.79 in the other two). The bias-alone runs carry no condition-specific term, so conditions that share a set of collective variables were scored on the same runs (7 distinct sets of runs for 14 conditions), and their outcomes are not independent.

### Replication

Against five new, independent unguided runs, 9 of the 11 successful conditions held. With the ten unguided runs pooled as the comparison, no FF or EnHD condition changed direction, and two ratios fell by about half (FF helix 4 unwound 9.1 *→* 5.0; EnHD helix-1 docking contacts partly lost 6.3 *→* 3.9). The windows were chosen from the same unguided runs that serve as the comparison; the new unguided runs remove this dependence from the comparison but not from the choice of windows.

## Supplementary Note 7. Compute cost

GPU-hours are the elapsed time of each job on one GPU, on NVIDIA V100 GPUs unless stated.

| **Run batch** | **V100 GPU-h** | **Runs in Fig. 1b** | **Note** |
|---|---|---|---|
| First pre-specified test of guidance schemes | 56.3 | 45 | FF, SH3 and EnHD: unguided, OPES on start-structure variables and soft-mode OPES, five runs each; counted once with the 300-cycle continuation |
| Summed multi-variable OPES bias | 24.8 (+1.95 A100) | 15 | also 15 runs of a first condition-restraint test, not analysed and not counted (Supplementary Note 8) |
| 300-cycle continuation of the first test | 37.7 (+9.19 A100) | (the same 45) |  |
| Minima hopping, REAP, Deep-LDA | 36.9 | 45 |  |
| Switching between schemes, ladder of conditioning temperatures, go-with-the-winners splitting | 40.6 | 45 |  |
| Tuned schemes | 186.3 | 55 | 373 runs: tuning on Ala12, AAPAA and GB3, verification, tests on FF, EnHD and SH3, and five default schemes on SH3; the 55 counted are the tuned minima-hopping and REAP runs on FF, EnHD and SH3 and the five default schemes on SH3 |
| Peptides against a converged reference (Ala5, AAPAA, Ala12) | 48.0 | 10 | the unguided and OPES-guided runs of Ala12 from the extended chain |
| Asking for a structural feature (14 conditions besides the negative control) | 59.3 (+0.95 A100) | — | checked separately: no inverted centre |
| Component removal | 88.3 | — | 105 runs; checked separately: no inverted centre |
| Replication against new unguided runs | 31.6 | — |  |
| Generative model vs mode-based searches | 34.3 | 40 | soft-mode and elastic-network runs on GB3, FF, SH3 and EnHD at the model's step |
| Larger mode-based steps on EnHD | 17.5 | 20 |  |
| GB3 study | 16.6 | — |  |
| T4 lysozyme | 22.6 | — |  |
| Self-training attempts 1, 2, 3 | 24.9, 64.6, 66.5 | 5 | the unguided GB3 runs of the model before retraining, which are also the model runs of the GB3 mode comparison |
| Training the model (all stages) | about 7.3 for the parameters used (about 11 for the whole lineage) | — |  |
| Total |  | 280 |  |

The 280 runs of Fig. 1b, in which no kept structure contains an inverted centre (0 of 803,971 kept structures), are the runs listed in the column “Runs in Fig. 1b”: 60 control runs without the model, 25 unguided runs (FF, SH3 and EnHD 15, GB3 5, Ala12 5) and 195 guided runs. Runs extended from 150 to 300 cycles are counted once. Runs of the OPES tuning study and the 15 runs of the first condition-restraint test made within the summed-bias study are not counted. The guided runs that request a feature (Fig. 4) and the component-removal runs were checked separately and contain no inverted centre either.

Representative cost of one unguided run: 0.5–1.4 V100 GPU-hours for 300 cycles on the peptides, about 1 V100 GPU-hour for 150 cycles on the folded domains.

## Supplementary Note 8. Pre-specification

The protocol of each study was written before its production runs, and deviations from it were recorded. Protocols, deviation records and study reports are available from the author on request. There are two exceptions: the comparison of the peptides with the converged reference had no separate protocol, and the de-duplication check of the FF counts (Methods, Structural classes) was done after the main runs.

Further runs (an OPES tuning study, a first test of the condition restraint made within the summed-bias study, unguided runs on five further small proteins and peptides, and an implicit-solvent check) were not analysed, and an attempt to compute local free energies of the GB3 basins did not converge; none of these supports a statement here.

## Supplementary Note 9. The generative model: representation, network, data and training

This Note gives the model details summarised in Methods (The generative model).

### Representation

Each residue frame is built from its N, C*α* and C atoms. Given the current structure, the amino-acid sequence, a lag time *τ* and a temperature label, the model generates for every residue the rigid-body displacement of its frame after *τ* , written in the residue’s own frame as a translation plus an axis-angle rotation (six numbers per residue), so the generated structure moves with the input. Updates are predicted from rotation- and translation-invariant edge features of a nearest-neighbour residue graph, so the generated distribution is equivariant under rotations and translations (SE(3)-equivariant) by construction. Side chains, solvent and the orientation of the peptide planes are not modelled; they are reconstructed and verified afterwards (Methods, All-atom rebuild; Force field, minimisation and quality filters).

### Network and training objective

The network is a message-passing graph network of 6 layers with 256 hidden units (2.47 million parameters). Each residue is connected to its 12 nearest C*α* neighbours. Edge features are invariant: the neighbour’s position in the residue’s frame, the distance and the relative rotation. Node features encode residue type (20 amino acids plus one unknown class), chain and sequence position. The lag enters through a sinusoidal embedding and the temperature through an 8-dimensional embedding. The network predicts the noise added to the normalised displacement, with 200 noise levels in training; displacements are normalised per component by scales fitted to the training data. The loss is the squared error of the predicted noise, averaged over the residues of each protein and then over proteins, so that large proteins do not dominate. Generation uses 20 stochastic reverse-diffusion steps, and a soft excluded-volume (Weeks–Chandler–Andersen) term guides the predicted clean structure at each step.

### Data

All training trajectories are public all-atom MD simulations from other groups; no simulation of our own entered the training.

- *ATLAS.* 1,938 protein chains, using the first of the three replicas per chain: 100 ns at 300 K with a frame every 100 ps (1,001 frames per chain; 1,939,938 frames in total). Chains range from 38 to 2,128 residues (median 175).
- *mdCATH.* 1,000 CATH domains (a subset of the database), 50 to 500 residues (median 120). Each domain has five temperatures (320, 348, 379, 413 and 450 K) with five replicas each, giving 11,041,709 frames. The frame interval was taken as 1 ns. mdCATH was used only in the first stage of training.

Training examples are pairs of frames from the same trajectory separated by one of the lags in the lag list; pairs never span two trajectories. Proteins were sampled in proportion to their number of frames. ATLAS frames carry the temperature label 300 K, and mdCATH frames carry their simulation temperature.

### Training stages

The parameters used here are the end of a three-stage lineage, in which each stage resumed the parameters and optimiser state of the previous one.

1. *Stage 1 (90,000 steps; ATLAS and mdCATH).* Training started from random parameters with lags of 2, 5 and 10 ns, under a temperature curriculum in which the highest mdCATH temperature allowed rose from 320 K to 450 K over the first 25,000 steps. Time-reversal augmentation was applied to half of the examples: the pair (*x_t_*_+*τ*_ *, x_t_*) was used as well as (*x_t_, x_t_*_+*τ*_ ).
2. *Stage 2 (20,000 steps; ATLAS only).* This stage tested a soft geometric penalty on the generated C*α* trace in the training loss, at weights 0, 0.1 and 0.3. The variant without the penalty was kept, because the penalty pulled consecutive C*α*–C*α* distances to about 4.5 Å instead of 3.8 Å.
3. *Stage 3 (20,000 steps; ATLAS only), which produced the parameters used.* The lag list was widened to nine values (0.1, 0.2, 0.5, 1, 2, 5, 10, 20 and 50 ns), and time reversal was off. The short lags were added because generation at a lag below the shortest training lag had produced non-finite coordinates, and the long lags so that the model would see displacements comparable to the slowest relaxation within a 100-ns trajectory.

All stages used Adam with learning rate 10*^−^*^3^, gradient-norm clipping at 1.0 and mixed precision, and each optimiser step accumulated four batches of up to 2,000 residues. The lineage comprises 130,000 optimiser steps, and training the parameters used took about 7.3 GPU-hours.

### Training set and choice of parameters

The model was trained on all 1,938 ATLAS chains and, in stage 1, on all 1,000 mdCATH domains; no proteins were set aside, and the training loss, the only quantity monitored during training, measures the fit to the training data. The parameters used are the last set in the lineage that was trained on many proteins and not adapted to one; per-protein retrained versions were not used, because the aim is one model for all systems without system-specific MD, and no formal comparison between candidate sets of parameters was made for the search.

### Plane-rotation network of the rebuild

Given two consecutive C*α* positions, a planar trans peptide unit with Engh–Huber geometry is fixed up to one angle, the rotation of the plane about the C*α*–C*α* axis. A small network with three hidden layers of 256 units predicts this angle from the local C*α* window (residues *i −* 2 to *i* + 3: virtual bond angles and dihedrals, chain ends, Gly and Pro positions and cis units). Training used 329,945 peptide units from 1,485 X-ray chains at *≤* 1.6 Å resolution, one chain per 30%-identity cluster, and a tenth of the entries (205 chains) was set aside. On those chains the median error is 5.5° (90th percentile 17.8°), and N, C and O are placed with RMS errors of 0.12, 0.12 and 0.37 Å.

